# Rethinking spectral similarity in metabolomics through spectrum-to-reference similarity

**DOI:** 10.64898/2026.12.09.772733

**Authors:** Frederick Zhang, Yan Zhou Chen, Soha Hassoun

## Abstract

Untargeted metabolomics relies on tandem mass spectral similarity to identify structurally related compounds. While spectral similarity quantifies *spectrum-to-spectrum* relationships without knowledge of their molecular structure, the availability of a known reference structure and its spectrum presents an opportunity to quantify spectrum-to-reference relationships. We introduce a *spectrum-to-reference* similarity paradigm that leverages both the spectrum and molecular structure of a reference to characterize its relationship with a query spectrum. We define Reference Structural Similarity (RSS) as the fraction of a reference molecule conserved in a query molecule. We show that RSS correlates more strongly with fingerprint Tanimoto similarity (Spearman ***ρ* = 0.765**) than with spectral similarity (***ρ* = 0.361**). To estimate RSS for a query spectrum based on a reference and predict the relevant conserved substructure, we develop MolHighlighter, a deep-learning model that predicts atom-level conservation probabilities. We demonstrate that the predicted RSS (pRSS) correlates strongly with Tanimoto similarity (***ρ* = 0.710)**. Applied to molecular networks from a human fecal metabolomics study, MolHighlighter reveals shared molecular substructures consistent with amino acid-conjugated bile acids in previously unannotated features whose abundances vary across an industrialization gradient. Our work establishes that, when a reference molecular structure is available, *spectrum-to-reference* provides a more informative characterization of molecular relationships than conventional *spectrum-to-spectrum* similarity, opening new opportunities for partial structural annotation of unknown metabolites.

## 1 Introduction

Untargeted metabolomics using tandem mass spectrometry (MS/MS) has become a cornerstone of chemical discovery, enabling the investigation of biological pathways, microbial metabolism, disease mechanisms, environmental processes, and natural product biosynthesis [1, 2]. Despite this potential, incomplete spectral libraries, the immense diversity of naturally occurring compounds, instrument-dependent fragmentation variability, and the difficulty of inferring molecular structure from fragmentation patterns leave a substantial fraction of detected metabolites unannotated [3]. However, unknown metabolites are often structurally related to known compounds with measured spectra, as shared molecular substructures can give rise to similar fragmentation patterns [4–6]. Leveraging such relationships offers an opportunity to gain structural insights even when complete molecular identification is not possible.

Traditional spectral similarity methods, such as cosine similarity, modified cosine similarities [4, 7], and spectral entropy similarity [8], have long been used to identify relationships between tandem mass spectra based on shared fragmentation patterns. Recent learned approaches, including self-supervised spectral representation methods such as Spec2Vec [7] and DreaMS [9], and supervised similarity models such as MS2DeepScore [10], have advanced the estimation of molecular structural relatedness from tandem mass spectra (Fig. 1a). Indeed, spectral similarity underpins widely used analytical approaches, including analog retrieval with MS2Query [11], large-scale spectral repository searches with MASST [12], and molecular networking [13, 14].

**Fig. 1:**
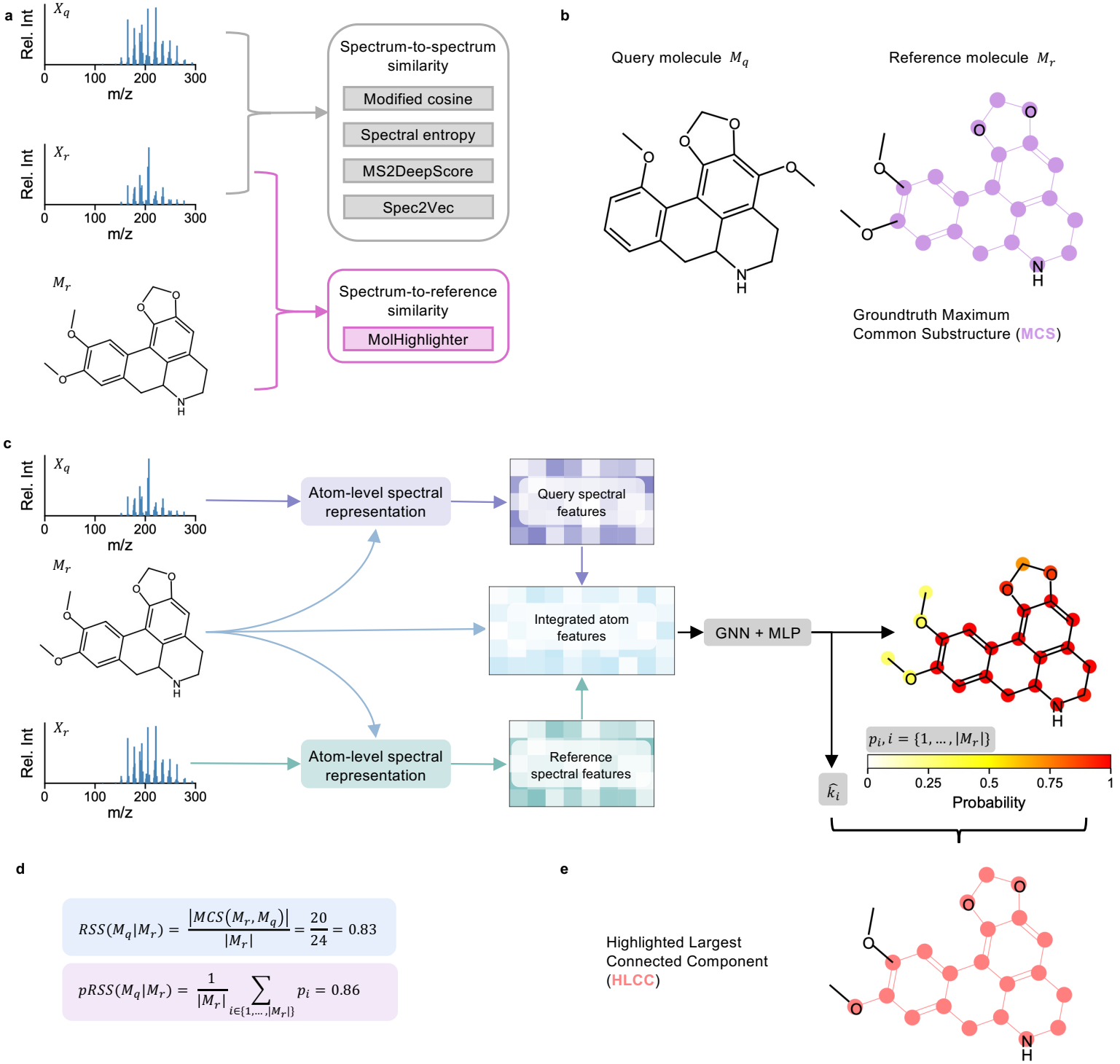
Comparison between spectrum-to-spectrum and spectrum-to-reference similarity and the MolHighlighter’s framework and objectives. **a** Spectrum-to-spectrum similarity considers two spectra in isolation whereas spectrum-to-reference similarity considers the query spectrum and the reference spectrum-molecule pair. **b** The maximum common substructure (MCS) is defined as the largest shared component between a query molecule *M*_*q*_ and a reference molecule *M*_*r*_. **c** Given a query spectrum *X*_*q*_, a reference molecule *M*_*r*_, and a reference spectrum *X*_*r*_, MolHighlighter leverages atom-level spectral representation to produce query spectral features and reference spectral features to construct integrated atom features, which are used to predict *p*_*i*_, the probability that each atom in *M*_*r*_ is conserved in *M*_*q*_, and *k*_*i*_, the predicted number of conserved atoms. **d** The average of atom-probabilities from MolHighlighter estimates the predicted RSS (pRSS). **e** The atom probabilities, combined with the predicted *k*_*i*_, reconstruct the highlighted largest connected component (HLCC), a coherent substructure representing the predicted MCS.

While spectral similarity methods identify and organize relationships among metabolites, they provide limited insight into the molecular substructures that give rise to spectral similarity. Several computational approaches have therefore sought to extract structural information from similar spectra. As metabolites connected through biochemical transformations often retain shared molecular substructures, methods such as iMet [15] and MetDNA [16] leverage metabolic reaction relationships with spectral similarity to support the annotation of related metabolites, while BAM [17] uses known biochemical transformations to interpret structural relationships within molecular networks. Without any biochemical guidance, ModiFinder [18] uses shared and shifted fragment peaks in the paired spectra to identify a single molecular modification site within a known reference structure. However, structurally related metabolites may differ at more than one site. Despite these advances, a general approach for quantifying the extent of structural conservation and for identifying specific molecular substructures shared between known and unknown metabolites remains lacking.

Here, we introduce spectrum-to-reference similarity as an alternative to conventional spectrum-to-spectrum similarity when a reference molecular structure is available. Rather than comparing two spectra in isolation, spectrum-to-reference similarity characterizes the structural relationship between a query spectrum and a reference spectrum–molecule pair. To formalize this concept, we introduce Reference Structural Similarity (RSS), defined as the fraction of atoms in the reference molecular structure that are conserved in the query molecule, as determined by their maximum common substructure (MCS). Importantly, we show that RSS correlates substantially more strongly with fingerprint-based molecular structural similarity than conventional spectral similarity does, underscoring its value as a structurally informative measure of molecular relatedness.

Although RSS can be calculated when both molecular structures are known, its estimation from spectral evidence when the query structure is unknown is a challenge. We therefore develop MolHighlighter, a deep-learning model for estimating RSS and identifying shared molecular substructures. MolHighlighter is trained using paired molecular structures and their associated spectra, with the MCS between each molecular pair providing supervision for atom-level conservation and MCS size prediction (Fig. 1b). During inference, given a reference molecule with its associated spectrum and a query spectrum whose molecular structure is unknown, MolHighlighter predicts the probability that each reference atom is conserved in the query molecule, as well as the MCS size (Fig. 1c). The predicted atom-level probabilities enable the estimation of predicted RSS (pRSS) and the reconstruction of a conserved molecular substructure, represented by the Highlighted Largest Connected Component (HLCC) (Fig. 1d, e). At inference, MolHighlighter analyzes the query spectrum against the reference and provides through the HLCC the partial structural annotation of an otherwise unknown compound. This approach provides a foundation for interpreting spectral relationships and supporting potential downstream applications such as molecular networking, retreival re-ranking, annotation propagation, and scaffold-constrained molecular generation.

We train and evaluate MolHighlighter using spectral pairs derived from the MS2DeepScore benchmark, spanning a broad range of molecular structural similarities. We show that MolHighlighter’s pRSS correlates substantially more strongly with fingerprint-based molecular structural similarity than conventional spectral similarity does, and that conserved-substructure reconstruction improves with increasing molecular structural similarity. Comparison with FRIGID [19], a de novo molecular generation model, demonstrates the value of reference-guided partial structural annotation, with MolHighlighter achieving substantially higher precision in identifying molecular structure shared with the query compound. Finally, we demonstrate the practical utility of MolHighlighter in molecular networking by providing structural interpretations of network edges and supporting the putative annotation of previously unannotated molecular clusters in a biological case study. Our results establish spectrum-to-reference similarity as a foundation for interpreting spectral relationships, with MolHighlighter enabling the translation of spectral relationships into partial structural annotations.

## 2 Results and Discussion

### 2.1 Beyond spectral similarity: RSS exhibits stronger agreement with fingerprint-based molecular similarity

We first examined the relationships among RSS, fingerprint-based molecular similarity, and spectral similarity using the MS2DeepScore benchmark dataset. Modified cosine similarity showed a weak correlation with Tanimoto similarity (Spearman’s *ρ* = 0.367; Fig. 2a), indicating that spectral similarity does not necessarily reflect overall molecular structural similarity.

**Fig. 2:**
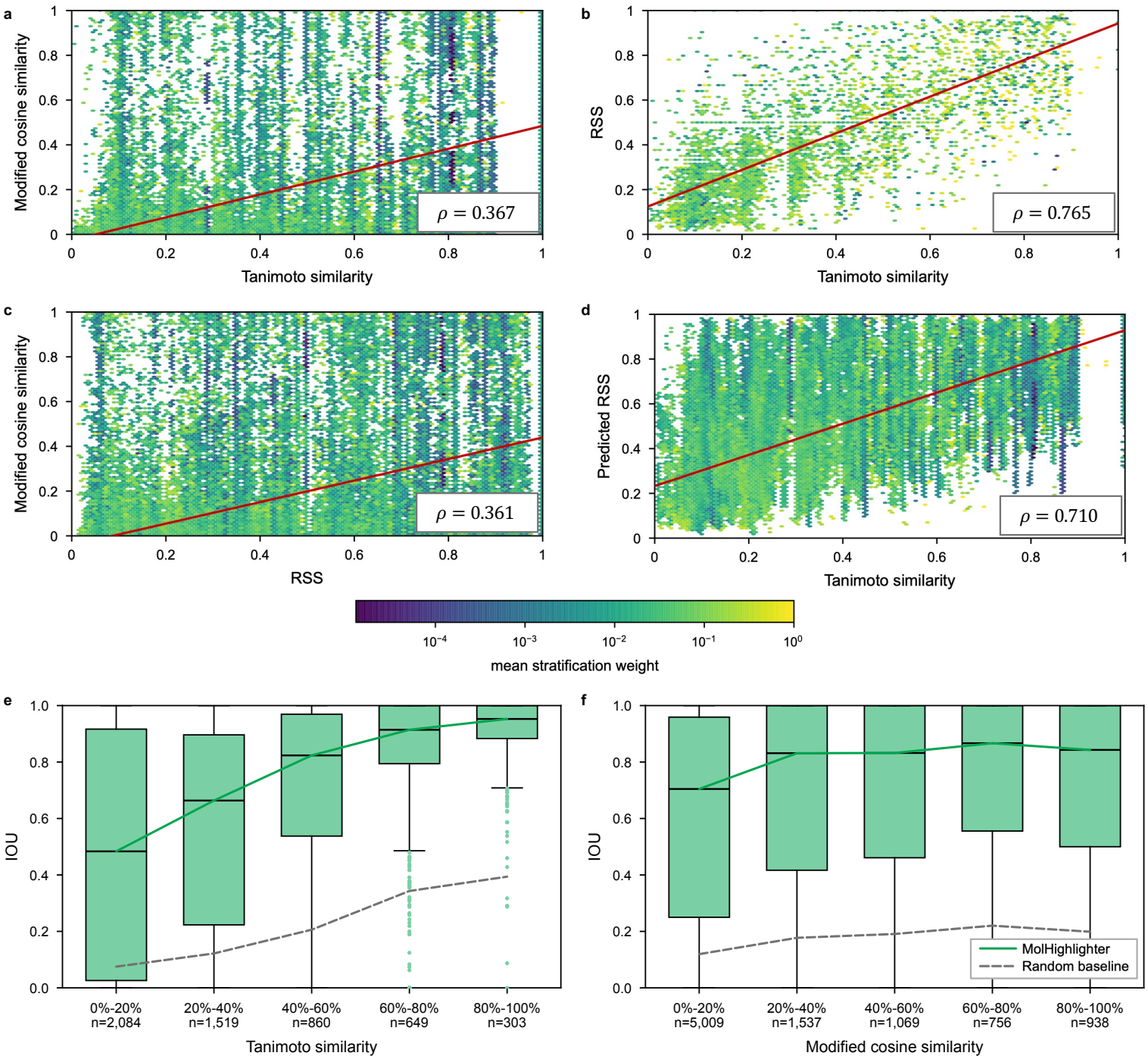
Relationships among Tanimoto similarity, modified cosine similarity, and reference structural similarity (RSS), and MolHighlighter performance across structural and spectral similarity ranges. Scatter plots showing the relationships between **a** modified cosine similarity and Tanimoto similarity, **b** RSS and Tanimoto similarity, **c** modified cosine similarity and RSS, and **d** predicted RSS and Tanimoto similarity. Each point represents a molecular pair and is colored according to its mean stratification weight across the corresponding spectral pairs. Spearman’s *ρ* values represent the mean correlation across 20,000 resampled molecular-pair datasets. Red lines indicate the mean ordinary least-squares fit across resamples. Boxplots showing MolHighlighter’s predicted intersection over union (IoU) using ground-truth *k*_*i*_, stratified by **e** Tanimoto similarity and **f** modified cosine similarity. *n* indicates the number of molecular pairs in each bin. Boxes represent the interquartile range (25th– 75th percentiles), with horizontal bars indicating the median. The solid green line and the dashed gray line connect the medians across bins for MolHighlighter and the random baseline, respectively.

In contrast, RSS exhibited a substantially stronger correlation with Tanimoto similarity (*ρ* = 0.765; Fig. 2b). RSS also exhibited a weak correlation with modified cosine similarity (Spearman’s *ρ* = 0.361; Fig. 2c), comparable to that observed between modified cosine and Tanimoto similarity. These findings demonstrate that spectral similarity is a poor indicator of molecular structural relatedness, both in terms of overall structural similarity and the extent of structural conservation relative to a known reference molecule. RSS, in contrast, directly quantifies the latter while exhibiting a substantially stronger association with fingerprint-based molecular similarity.

To examine the robustness of the relationship between RSS and Tanimoto similarity, we conducted a large-scale evaluation comprising approximately one million molecular pairs spanning a broad range of structural similarities and relative molecular sizes (Methods Sec. 4.1; Supplementary Fig. 1). The average RSS across both reference directions exhibited a strong correlation with Tanimoto similarity (*ρ* = 0.831). Importantly, strong correlations were also observed when using either the smaller (*ρ* = 0.797) or the larger (*ρ* = 0.734) molecule as the reference, indicating that the association between RSS and fingerprint-based molecular similarity is robust to the choice of reference molecule.

### 2.2 MolHighlighter Overview

Having established the value of RSS as a structurally informative measure of molecular relatedness, we next address the challenge of estimating RSS and identifying conserved molecular substructures when the query molecular structure is unknown. The key idea underlying our MolHighlighter model is to first interpret the query and reference spectra independently with respect to each atom in the reference molecule. Specifically, following the peak–atom alignment framework of FLARE [20], we compute a peak–atom similarity matrix describing how strongly each spectral peak is associated with each atom of the reference molecule. The information from all spectral peaks is then aggregated according to these similarities to construct a *spectrum-conditioned atom representation* for each atom. Consequently, each reference atom is associated with two spectrum-conditioned atom representations: one derived from the reference spectrum and one derived from the query spectrum.

MolHighlighter integrates the two atom-specific spectral representations with the intrinsic atomic features of the reference molecule. A graph neural network propagates information among neighboring atoms, integrating spectral evidence with molecular structural context. The resulting atom embeddings are concatenated with a global molecular embedding obtained through max pooling and passed to an MLP to predict atom-level conservation probabilities. These atom-level probabilities provide a chemically interpretable map of structural conservation across the reference molecule. The average conservation probability across all reference atoms defines the predicted RSS (pRSS). To recover a coherent conserved substructure, MolHighlighter additionally predicts its size, 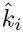. The model selects the 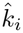 atoms with the highest conservation probabilities and retains their largest connected component, the HLCC. The HLCC thus provides a structural interpretation of the relationship between the reference and query molecules.

We train MolHighlighter using molecular pairs and their associated spectra derived from the MS2DeepScore dataset [21], a large collection of annotated tandem mass spectra compiled from multiple public spectral libraries and spanning more than 36,000 unique molecules. During training, atom-level supervision is obtained from the MCS between paired reference and query molecules. Atoms belonging to the MCS are labeled as conserved, while the number of atoms in the MCS provides supervision for MCS-size prediction. Through this joint supervision, MolHighlighter learns to quantify and identify structural conservation using a reference spectrum–molecule pair and a query spectrum.

### 2.3 MolHighlighter estimates RSS and predicts conserved molecular substructures

We first evaluated the accuracy of pRSS in estimating ground-truth RSS across the benchmark dataset. The pRSS exhibited a strong correlation with Tanimoto similarity (Spearman’s *ρ* = 0.710, Fig. 2d), substantially exceeding that observed between modified cosine and Tanimoto similarity (*ρ* = 0.367). Further, pRSS exhibited a strong correlation with ground-truth RSS (*ρ* = 0.853). By leveraging the reference molecular structure alongside spectral information, MolHighlighter provides a more informative measure of molecular structural relatedness, as evidenced by its stronger association with fingerprint-based molecular similarity.

While pRSS estimates the fraction of reference atoms conserved in the query molecule, the underlying atom-level predictions also identify which atoms are conserved. We evaluated the accuracy of conserved-substructure reconstruction using intersection over union (IoU), defined as the ratio of the intersection to the union of the predicted HLCC and ground-truth MCS atom sets. Because structurally similar molecules tend to share a larger fraction of their atoms, higher reconstruction accuracy may partly reflect reduced task difficulty. To account for this possibility, we examined IoU for both MolHighlighter and the random baseline across molecular and spectral similarity ranges. Across the benchmark dataset, MolHighlighter achieved a mean IoU of 0.543 when reconstructing conserved molecular substructures using the predicted MCS size, compared to 0.196 for a random baseline that selects 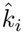 atoms without using spectral information. Importantly, IoU increased with Tanimoto similarity (*ρ* = 0.331), with MolHighlighter exhibiting an increasing performance advantage over the random baseline (Fig. 2e). A similar, although less pronounced, trend was observed with modified cosine similarity (*ρ* = 0.163) (Fig. 2f). The increasing advantage over the random baseline suggests that improvements in reconstruction accuracy cannot be attributed solely to reduced task difficulty. These findings demonstrate that MolHighlighter more effectively identifies conserved molecular substructures as molecular or spectral similarity increases.

To assess the utility of conserved-substructure prediction for partial molecular annotation, we compared MolHighlighter with FRIGID [19], a de novo molecular generation method. Unlike the preceding evaluation against the ground-truth MCS, here we evaluated the predicted structures against the ground-truth query molecule. Across three modified cosine similarity thresholds (0.75, 0.85, and 0.95), MolHighlighter achieved substantially higher precision than FRIGID (0.73–0.75 versus 0.42–0.43). That is, a substantially greater fraction of the molecular structure predicted by MolHighlighter is present in the query molecule. As expected, MolHighlighter’s recall (0.35–0.38) was lower than FRIGID’s (0.42–0.43), because the extent of structural conservation between the reference and query molecules imposes an upper bound on achievable recall, as demonstrated by the oracle MCS (0.46–0.49). Despite its lower recall, MolHighlighter achieved slightly higher IoU (0.33–0.36) than FRIGID (0.31– 0.32), as MolHighlighter’s substantially higher precision compensated for its lower recall. More details are provided in Supplementary Table 1; methods section 4.9. These results highlight the complementary value of reference-guided partial structural annotation when complete molecular identification remains challenging.

### 2.4 Atom-specific spectral representations improve conserved-substructure reconstruction

We assess the impact of two architectural design choices on conserved-substructure prediction. The first concerns how spectral information is incorporated into the reference molecular graph. We distinguish between atom-specific spectral representations, which leverage FLARE-style atom–peak alignments to aggregate spectral information separately for each reference atom, and spectrum-level representations, where the same spectral representation is shared across all reference atoms. The second concerns whether the pretrained FLARE encoder is kept frozen or jointly fine-tuned with the other model components. To assess the contributions of these design choices, we developed three variants of MolHighlighter (Supplementary Fig. 2).

Two variants replace atom-specific spectral representations with non-atom specific spectrum-level representations that are concatenated with the molecular atom embeddings. MH-FormulaTransformer (MH-FT) retains the same formula-transformer-based spectrum encoder as MolHighlighter but uses the same spectrum-level representation for each reference atom, thereby isolating the contribution of atom-specific spectral representations. MH-DreaMS (MH-D) instead uses a frozen pretrained DreaMS encoder [9], allowing assessment of an alternative spectral representation. The third variant, MH-FrozenFLARE (MH-FF), retains the MolHighlighter architecture but uses a frozen pretrained FLARE [20] spectrum encoder to compute atom–peak similarity matrices. The GNN, probability prediction head, and *k*_*i*_ prediction head remain trainable, thereby assessing the contribution of joint fine-tuning of the spectral encoder.

We compared the models on three aspects of conserved-substructure prediction (Fig. 3): identification of conserved atoms using precision, recall, and exact MCS match rate, MCS size estimation using the Mean Absolute Error (MAE), and substructure reconstruction using IoU with both ground-truth and predicted MCS sizes. MolHighlighter consistently outperforms its variants. Although the models exhibit broadly comparable atom-level precision and recall across different numbers of top-ranked reference atoms (Fig. 3a,b), more pronounced differences emerge when evaluating their ability to identify the complete set of conserved atoms. Exact MCS match rate measures the fraction of instances in which all ground-truth MCS atoms are ranked above all non-MCS atoms. MolHighlighter achieves a higher exact MCS match rate than its variants (Fig. 3c), indicating that MolHighlighter more frequently ranks the *entire* set of conserved atoms above all non-conserved atoms. MolHighlighter also provides more accurate estimates of MCS size, achieving the lowest MAE in predicting *k*_*i*_ (Fig. 3d).

**Fig. 3:**
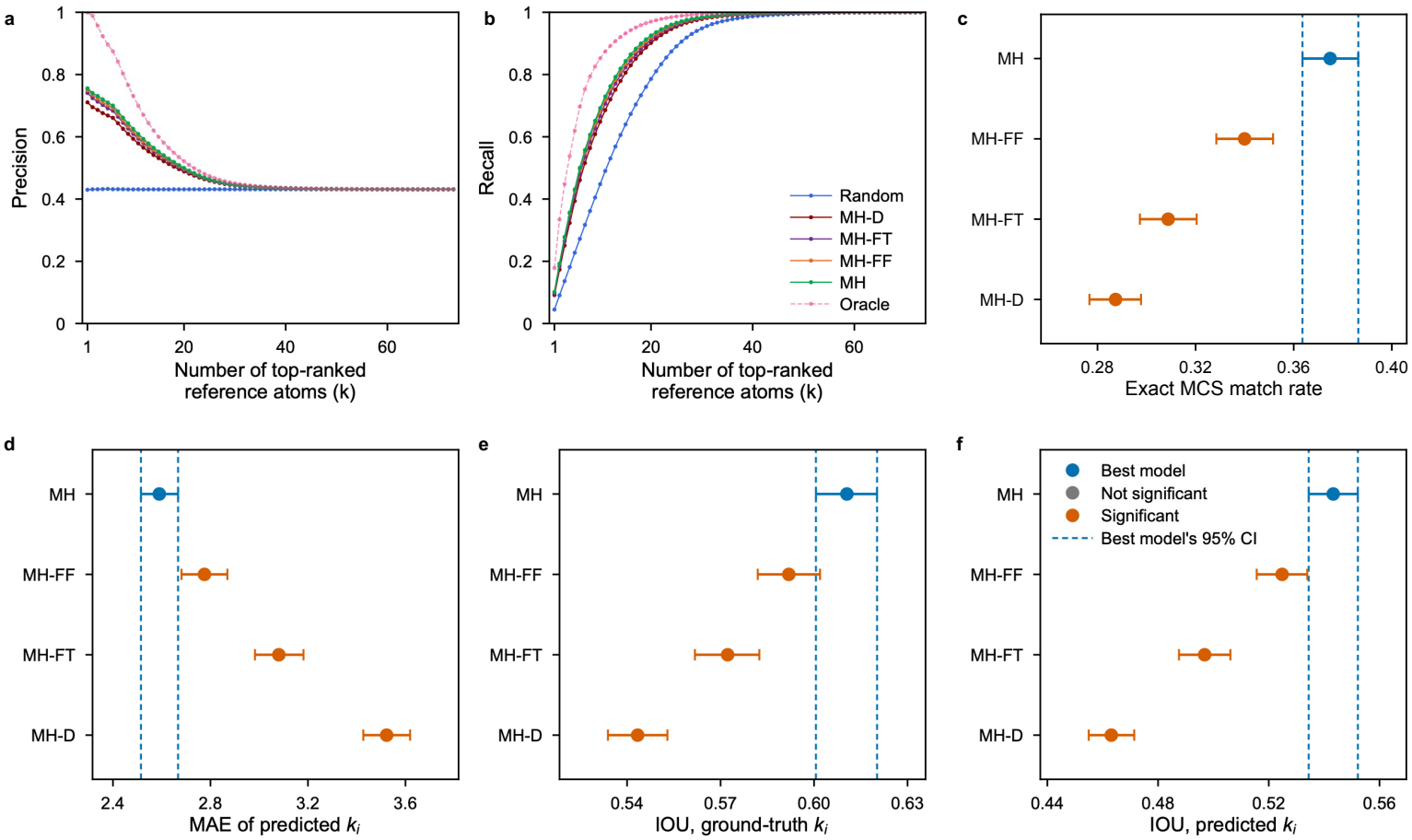
Performance comparison of MolHighlighter and its model variations. **a** Precision and **b** recall across varying numbers of top-ranked reference atoms (*k*). Comparison of model performance in terms of **c** exact MCS match rate, **d** mean absolute error (MAE) in predicting *k*_*i*_, **e** intersection over union (IoU) using ground-truth *k*_*i*_, and **f** IoU using predicted *k*_*i*_. Error bars indicate 95% confidence intervals. In panels **c–f**, the best-performing model is shown in blue, while other model variations are colored gray or orange according to whether their performance is statistically significantly different from the best model (orange) or not (gray). Dashed blue lines indicate the 95% confidence interval of the best-performing model.

MolHighlighter’s advantage over its variants is also evident in conserved-substructure reconstruction. When the ground-truth *k*_*i*_ is provided, MolHighlighter achieves higher IoU than all its variants (Fig. 3e), indicating that its predictions more accurately identify the constituent atoms of the conserved substructure independently of MCS size estimation. This advantage is retained when using the predicted *k*_*i*_ (Fig. 3f). Our results indicate that both atom-specific spectral representation and joint fine-tuning of the spectral encoder contribute to more accurate MCS reconstruction. Exact metric values, 95% bootstrap confidence intervals, and additional results for average precision, MCS size prediction accuracy, and precision and recall at ground-truth or predicted MCS sizes are provided in Supplementary Table 2.

### 2.5 MolHighlighter enhances molecular networking through reference-guided structural interpretation

Molecular networking [13, 14] is widely used in untargeted metabolomics to visualize chemical space and organize spectra from potentially structurally related metabolites. In these networks, nodes represent MS/MS spectral features, while edges connect features based on spectral similarity. However, as we demonstrated earlier (Section 2.1), spectral similarity is an imperfect proxy for molecular relatedness. Further, spectral similarity does not reveal which molecular regions are shared between connected features. MolHighlighter can enhance molecular networking in two ways: (a) by identifying conserved substructures between annotated and unannotated nodes to provide structural interpretations of network edges, and, (b) by supporting the annotation of unannotated molecular clusters using structurally related reference compounds. These capabilities transform spectral similarity relationships into interpretable structural hypotheses, enhancing the utility of molecular networking for metabolite discovery and enabling richer biological interpretations of previously unannotated features.

We demonstrate these capabilities using data from a study of the human fecal metabolome across populations with differing levels of industrialization [22]. The study investigated how differences in lifestyle and industrialization are associated with variation in gut microbial metabolites, providing a relevant setting for exploring relationships between annotated and unannotated metabolites. In the original study, feature-based molecular networking was performed using GNPS [13], with edges connecting spectral features having a modified cosine similarity of at least 0.7. Metabolite annotations were obtained by matching spectra against publicly available reference spectral libraries.

We first used MolHighlighter to provide structural interpretations of edges in a molecular network containing amino acids and dipeptides (Fig. 4). For each selected pair, an annotated feature served as the reference, allowing MolHighlighter to predict the molecular substructure conserved between the reference and query. In the first example, norleucine serves as the reference for Leu-Val, and MolHighlighter highlights their shared structural region. In the second, 4-hydroxy-2-quinolinecarboxylic acid serves as the reference for the unannotated feature 31095, with MolHighlighter identifying the quinoline moiety as a conserved substructure. In the third, methyl 2-[(2-hydroxy-3-methylbutanoyl)amino]-3-methylbutanoate serves as the reference for the unannotated feature 22553. MolHighlighter predicts conservation of the amide linkage and adjacent branched aliphatic region, suggesting that the unknown metabolite shares structural features with this modified dipeptide. These examples demonstrate how MolHighlighter adds substructure-level interpretations to spectral similarity relationships and, when the query spectrum is unannotated, provides putative structural hypotheses for unknown metabolites.

**Fig. 4:**
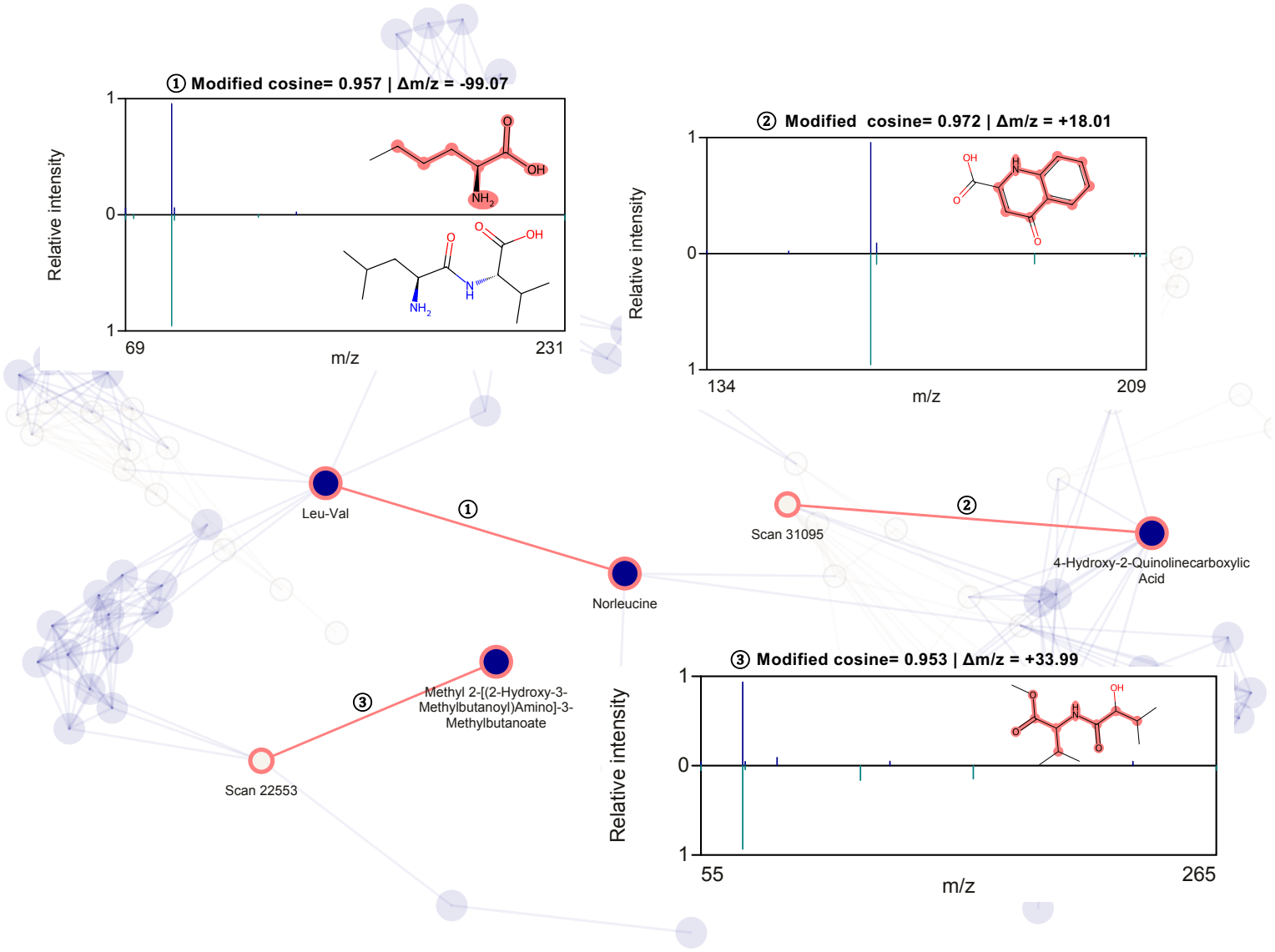
Examples of MolHighlighter explanations for selected feature pairs in a GNPS-based molecular network of amino acids and dipeptides from Haffner et al. Each node represents a spectral feature, and edges connect features with high MS/MS spectral cosine similarity. Annotated features are shown as filled dark-blue nodes, whereas unannotated features are shown as hollow nodes. For each highlighted edge (1–3), the mirror plot compares the reference spectrum (top) and query spectrum (bottom), with corresponding conserved substructures highlighted in red on the molecular structures. The modified cosine similarity and precursor mass difference (Δ *m/z*) are reported for each pair.

We next investigated whether MolHighlighter could support the putative annotation of unannotated molecular clusters using structurally related annotated nodes within the network. The original study identified amino acid-conjugated bile acids as a metabolite class exhibiting differences in abundance across populations with differing levels of industrialization, where 10 of the 12 annotated amino acid-conjugated bile acids were more abundant in industrial populations than in rural and isolated traditional settings. To investigate whether this abundance pattern extended to potentially related unannotated features, we focused on molecular clusters connected to the differentially abundant, annotated leucine-conjugated CHDCA node. From each cluster, we selected the node with the highest spectral similarity to this reference and applied MolHighlighter to predict conserved substructures. Two unannotated clusters, 35362 and 39311, exhibited conserved structural regions consistent with amino acid-conjugated bile acids (Fig. 5). These predictions provide support for their putative assignment to this metabolite class. Features representing both clusters also exhibited significantly higher abundance in industrial than traditional populations (Kruskal–Wallis tests, *P* = 0.002026 and *P* = 0.0005264, respectively). Further details of data processing are provided in Methods Sec. 4.10.

**Fig. 5:**
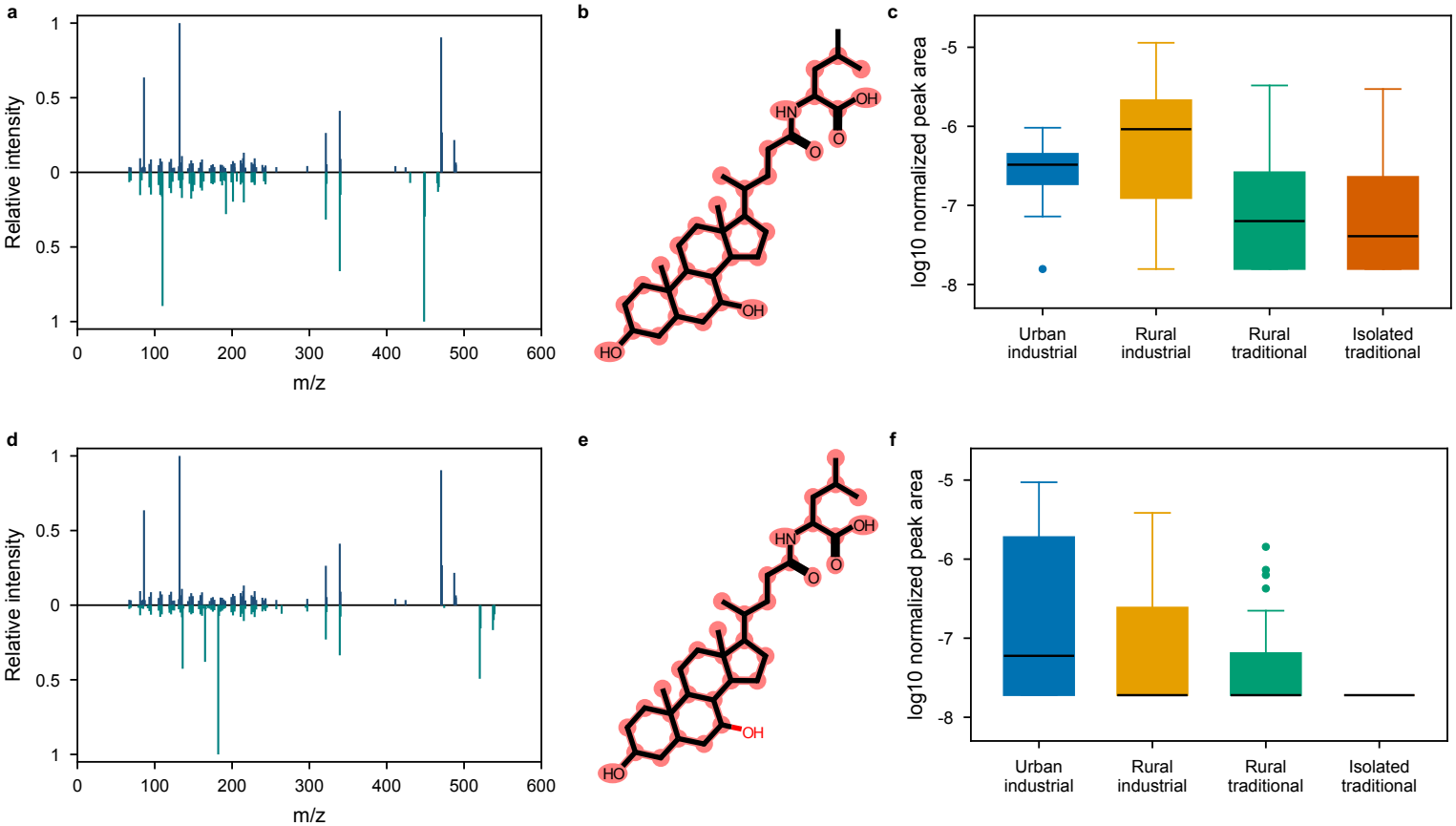
Conserved substructures in unannotated molecular network clusters 35362 and 39311 associated with leucine-conjugated CHDCA. **a, d** Mirror plots comparing the spectrum of leucine-conjugated CHDCA (top) with the most similar spectrum from unannotated clusters 35362 (a) and 39311 (d). Cosine similarity and precursor mass difference (Δ*m/z*) are indicated above each plot. **b, e** Predicted conserved substructures for representative unannotated features from clusters 35362 (b) and 39311 (e), highlighting motifs characteristic of amino acid–conjugated bile acids. **c, f** Distributions of normalized peak areas across industrialization categories for features in clusters 35362 (c) and 39311 (f). Both features show higher abundance in industrialized settings.

## 3 Conclusion

Spectral similarity is central to untargeted metabolomics. Our results demonstrate a limited correspondence between spectral similarity and molecular structural similarity, motivating the need for complementary measures of molecular relatedness. Leveraging the availability of reference spectra with known molecular structures, RSS quantifies the fraction of a reference structure conserved in a query molecule. Importantly, RSS correlates more strongly with conventional fingerprint structural similarity than spectral similarity does. By shifting the focus from spectrum-to-spectrum comparison to spectrum-to-reference similarity, RSS provides a more interpretable basis for characterizing structural relationships relative to known compounds.

To enable the practical use of RSS in untargeted metabolomics, we developed MolHighlighter, which estimates RSS directly from a query spectrum and a reference spectrum–molecule pair. Beyond predicting the RSS, MolHighlighter identifies conserved reference atoms and reconstructs their most likely connected substructure. Our evaluations demonstrate that MolHighlighter can recover meaningful conserved regions across a range of structural relationships. A key practical contribution of MolHighlighter is its ability to provide partial structural annotations for unknown metabolites, even when their complete molecular structures cannot be established. In a human fecal metabolomics study, we demonstrated how this capability transforms molecular networks from representations of spectral relatedness into structurally informative networks, where edges can be interpreted in terms of conserved molecular substructures. These structural insights support the putative annotation of previously unannotated features, expanding the scope of biological interpretation in untargeted metabolomics.

Our work opens several avenues for further improving reference-guided structural annotation. Given the observed improvement in conserved-substructure reconstruction with increasing molecular structural similarity, future work could explore strategies for identifying structurally informative references. Further improvements could incorporate multiple references, combine complementary conserved regions, and better quantify prediction uncertainty. Beyond molecular networking, spectrum-to-reference similarity and conserved-substructure prediction could support analog retrieval, structural annotation propagation, candidate prioritization, and substructure-constrained molecular generation. More broadly, RSS establishes a reference-dependent perspective on molecular relatedness, while MolHighlighter provides a means of estimating and interpreting this relationship from experimental spectra. Our work extends spectral similarity analysis toward more interpretable structural characterization and partial annotation of unknown metabolites.

## 4 Methods

### 4.1 RSS versus Tanimoto Similarity Evaluation

To examine the relationship between RSS and Tanimoto similarity at scale, we sampled molecular pairs from a collection of over 91 million molecules aggregated from the CASMI 2026 training [23], COCONUT [24], and PubChem [25] datasets. The sampling strategy ensured balanced representation across 10 Tanimoto similarity bins and three heavy-atom size-ratio bins (Supplementary Fig. 1a). Molecular fingerprints were computed using Morgan fingerprints (radius 2, 2048 bits, without chirality). The size ratio of a molecular pair was defined as min(HA_*A*_, HA_*B*_)*/* max(HA_*A*_, HA_*B*_) where HA_*A*_ and HA_*B*_ denote the numbers of heavy atoms in molecules *A* and *B*, respectively. In total, 947,897 molecular pairs were included in the evaluation.

Because RSS is asymmetric with respect to the choice of reference molecule, we evaluated its relationship with Tanimoto similarity by computing RSS in both directions, using each molecule in turn as the reference. We then averaged the two RSS values to obtain a symmetric measure for comparison with Tanimoto similarity (Supplementary Fig. 1b–d).

### 4.2 Maximum Common Substructure Prediction Problem Formulation

We formulate conserved-substructure prediction as a graph node classification problem over a reference molecular graph. Given a query spectrum *X*_*q*_ and an annotated reference spectrum–molecule pair (*X*_*r*_, *M*_*r*_), the goal is to identify the atoms of the reference molecule that are conserved in the unknown query molecule. Each spectrum *X* is represented as a set of *n* fragment peaks,

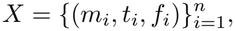

where *m*_*i*_ and *t*_*i*_ denote the mass-to-charge ratio and intensity of the *i*^th^ fragment ion, respectively, and *f*_*i*_ is the subformula annotation encoding the fragment’s elemental composition. The reference molecule is represented as a molecular graph *M*_*r*_ = (*V, E*), where *V* is the set of atoms and *E* is the set of chemical bonds.

The objective is to predict the Maximum Common Substructure (MCS) shared between the reference molecule *M*_*r*_ and the unknown query molecule corresponding to *X*_*q*_. The MCS is predicted by assigning each reference atom *v* ∈ *V* a probability of belonging to the conserved substructure.

Formally, a common substructure between the reference molecule *M*_*r*_ and query molecule *M*_*q*_ is defined as a connected subgraph *M*_*s*_ = (*V*_*s*_, *E*_*s*_). Connectivity requires that every pair of atoms in *V*_*s*_ is connected by a path consisting only of bonds in *E*_*s*_. Furthermore, *V*_*s*_ and *E*_*s*_ must each be subsets of the atoms and bonds of both *M*_*r*_ and *M*_*q*_. Among all valid common substructures, the *Maximum Common Substructure (MCS)* is defined as

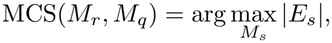

that is, the common substructure containing the maximum number of shared bonds.

### 4.3 MolHighlighter Architecture and Model Variants

We evaluate four related architectures for conserved-substructure prediction, all of which formulate the task as binary node classification over the reference molecular graph. Although the models differ in how spectral information is incorporated, they share the same overall architecture consisting of two sequential components: (1) construction of spectrum-conditioned node embeddings and (2) graph neural network (GNN)-based atom classification.

The first component integrates information from the reference spectrum *X*_*r*_ and query spectrum *X*_*q*_ to produce representations that condition each reference atom on the observed tandem mass spectra. The second component operates on the reference molecular graph using these spectrum-conditioned representations as node features and predicts, for each reference atom, the probability that it belongs to the MCS. An additional graph-level prediction estimates the size of the MCS, which is used during inference to determine the final set of conserved atoms.

The primary model, MolHighlighter, constructs atom-specific spectral representations by combining transformer-encoded spectra with atom–peak alignments produced by a pretrained and finetuned FLARE [20]. To evaluate the importance of finetuning FLARE, we additionally consider MolHighlighter-FrozenFLARE (MH-FF), which uses the same architecture but keeps the pretrained FLARE encoder fixed during training. We further compare against two model variations that do not use atom-level spectral conditioning. Instead, they compute a spectrum-level embeddings for the reference and query spectra, concatenate these embeddings, and broadcast the resulting representation to every node in the molecular graph. The two baselines differ only in the spectral encoder used: MolHighlighter-FormulaTransformer (MH-FT) employs the same transformer architecture used by MolHighlighter-DreaMS (MH-D) replaces it with a frozen pretrained DreaMS encoder [9].

The model architectures are depicted in Supplementary Fig. 2a for MolHighlighter and MH-FF and Supplementary Fig. 2b for MH-FT and MH-D, with the exact hyperparameters provided in Supplementary Table 3. The following sections describe the spectrum-conditioning module and the graph-based atom classification module in detail.

### 4.4 Spectral Representation

#### 4.4.1 FLARE-style Atom-level Spectral Representation

MolHighlighter constructs spectrum-conditioned node embeddings by associating information from the reference and query mass spectra with individual atoms of the reference molecular graph. Each mass spectrum is represented as a set of fragment peaks and encoded independently using a peak-subformula set transformer. Each peak is represented by its molecular subformula, encoded as a vector of elemental counts for C, H, Br, N, O, Cl, S, F, P, I, B, Si, Na, Se, As, Sn, Mg, Al, Cr, Fe, and Co, with each count normalized by the maximum value observed during training, together with its normalized intensity. The precursor peak is assigned an intensity of 1.1. If the precursor peak is absent from the observed spectrum, an additional precursor peak is inserted. The reference spectrum 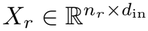 and the query spectrum 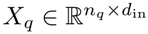are processed using a shared transformer encoder to produce atom-specific peak representations,

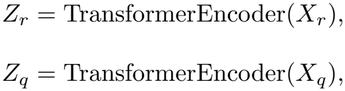

where 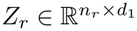 and 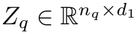 denote the sets of atom-specific peak embeddings for the reference and query spectra, respectively.

To associate spectral information with the reference molecular graph, MolHighlighter employs a pretrained FLARE model, which has learned atom–peak correspondences through cross-modal alignment between molecular graphs and tandem mass spectra. For each reference atom *v* ∈ *V*, FLARE predicts a similarity score between the atom and every spectral peak. The similarity scores are normalized across all peaks using a softmax operation to obtain attention weights.

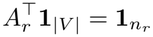

where 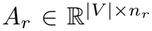 denotes the normalized similarity between each reference atom and reference peak, and **1**_*d*_ refers to an all-ones vector of dimension *d*. Similarly, 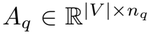 is computed as the normalized similarity between each reference atom and query peak.

The normalized attention weights are used to aggregate peak embeddings into an atom-specific spectral representation. This aggregation is a weighted sum and is performed independently for the reference and query spectra, producing reference-conditioned and query-conditioned atom representations, 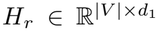 and 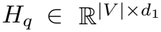, respectively.

The two spectrum-conditioned representations are concatenated and projected into a joint spectral embedding, 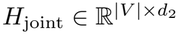, given by

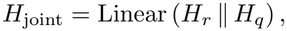

where ∥ denotes vector concatenation. The resulting joint spectral representation is concatenated with the intrinsic atom features of the reference molecule to form the initial node representation supplied to the graph neural network.

#### 4.4.2 Single-embedding Spectral Representation

To evaluate the importance of atom-level spectral representation, we consider two variations of MolHighlighter that replace FLARE-based atom–peak alignment with spectrum-level representations. Rather than constructing atom-specific spectral embeddings, both models encode the reference and query spectra into a single embedding vector for each spectrum. The resulting joint spectral embedding is then broadcast to every atom in the reference molecular graph before graph neural network processing.

The MH-FT variation uses the same transformer encoder as MolHighlighter to produce reference and query spectrum embeddings, 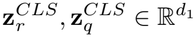, obtained from the transformer’s `[CLS]` token. In contrast, MH-D replaces the transformer with a frozen pretrained DreaMS encoder [9]. Apart from the choice of spectral encoder, the two models are identical.

The reference and query spectral embeddings are concatenated and projected into a joint spectral embedding,

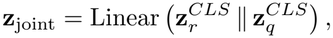

where 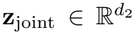. The joint spectral embedding is then broadcast to every atom and concatenated with the reference atom features, analogous to the atom-specific embedding *H*_joint_ used by MolHighlighter.

### 4.5 Maximum Common Substructure Prediction via Atom Classification

MCS prediction is performed as a binary node classification task over the reference molecular graph. The graph neural network operates on the spectrum-conditioned node embeddings constructed in the previous section, concatenated with intrinsic atomic features, giving *H*_0_,

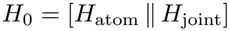

for MolHighlighter, or

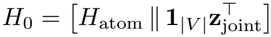

for MH-FT and MH-D.

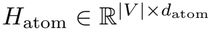 describes the intrinsic atomic features including atomic mass, element type, participating bond types, degree, valence, hybridization, hydrogen count, formal charge, number of radical electrons, chirality, and ring and aromaticity indicators.

A Graph Convolutional Network (GCN) is applied to the reference molecular graph to propagate information between neighboring atoms and produce contextualized node representations 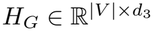:

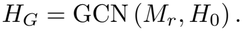

The resulting node representations integrate each atom’s local molecular environment with atom-specific spectral evidence derived from the reference and query spectra.

Node classification is performed using both local and global molecular context. A graph-level representation is first obtained by max pooling over the contextualized node representations,

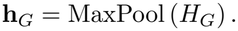

The contextualized node representation is concatenated with the graph-level representation and passed through a multilayer perceptron (MLP) with sigmoid activation to produce the predicted probabilities that each reference atom *v* ∈ *V* belongs to the MCS:

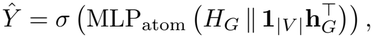

In addition to atom-level predictions, MolHighlighter predicts the size of the MCS. For molecule pair *i*, the ground-truth MCS size is defined as *k*_*i*_ = |MCS_*i*_|. To predict *k*_*i*_, the graph-level representation is passed through a separate multilayer perceptron followed by a softmax operation,

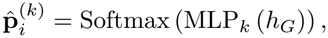

where 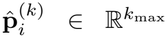 is the predicted categorical distribution over MCS sizes {1, …, *k*_max_}. The predicted size of the MCS, 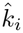 selected as follows:

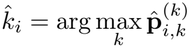

### 4.6 Loss Objective

The model is trained end-to-end using a combination of the atom classification loss, ℒ_atom_ and the MCS-size prediction loss, ℒ_*k*_ weighted by a hyperparameter *λ*_*k*_:

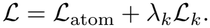

The atom classification loss uses binary cross-entropy (BCE) loss. A molecule pair can have multiple valid MCS alignments of equal size, a situation encountered in 16% of the molecular pairs in our benchmark dataset (Supplementary Fig. 3e). In such cases, all sets of atom labels are considered valid. For *N* molecule pairs, the loss is calculated as

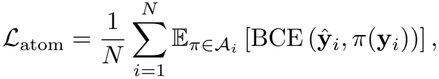

where *A*_*i*_ denotes the set of valid MCS alignments for molecule pair *i*, and *π*(**y**_*i*_) denotes the atom-label vector corresponding to alignment *π* ∈ *A* _*i*_. Further, BCE is defined as

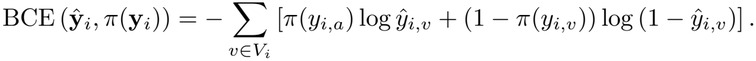

The MCS-size prediction loss uses categorical cross-entropy (CCE) loss defined as

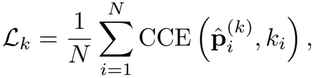

where

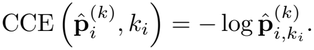

### 4.7 Evaluation Metrics

MolHighlighter predicts an atom-level conservation probability for each atom in the reference molecule, conditioned on a reference-query spectrum pair. These probabilities define a ranking of reference atoms according to their predicted likelihood of belonging to the MCS. We evaluate MolHighlighter’s performance in two aspects: atom-level conservation ranking and conserved-substructure recovery.

#### 4.7.1 Atom-Level Ranking

We first evaluate whether MolHighlighter correctly prioritizes atoms belonging to the ground-truth MCS, independently of the threshold used to convert the ranking into an explicit conserved substructure. We report average precision (AP) and Exact MCS match rate. Average precision evaluates the complete atom ranking by treating atoms belonging to the ground-truth MCS as positives and all remaining atoms as negatives. As the decision threshold moves down the ranked list, precision *P*_*i*_ and recall *R*_*i*_ are computed at each threshold. AP summarizes performance across these thresholds, measuring how consistently conserved atoms are ranked above non-conserved atoms throughout the full ranking. AP is defined as follows:

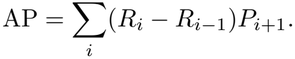

AP is computed independently for each data pair and summarized across the evaluation dataset using stratified averaging. Because the number of data pairs associated with each molecular pair can vary substantially, directly averaging across all data pairs would disproportionately weight molecular pairs with more observations. We therefore first average AP across all data pairs belonging to the same molecular pair and then average these values across molecular pairs, giving each molecular pair equal weight in the final reported metric.

Exact MCS match rate provides a stricter measure of ranking quality than AP by requiring perfect separation between conserved and non-conserved atoms. Let *k*_*i*_ = |*MCS*_*i*_| denote the number of atoms in the ground-truth MCS for molecule pair *i*, and let 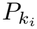 denote the set of the *k*_*i*_ highest-ranked atoms according to MolHighlighter’s predicted conservation probabilities. The ranking is considered exactly correct if all atoms in the ground-truth MCS are ranked above all non-MCS atoms, equivalently if 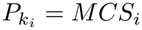. Exact MCS match rate is then defined as

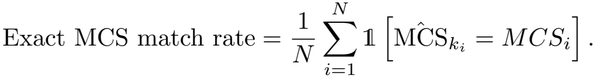

#### 4.7.2 Conserved Substructure Reconstruction

Atom-level ranking does not by itself define an explicit conserved substructure. To obtain a discrete MCS prediction, MolHighlighter must determine how many of the highest-ranked atoms to select. The model therefore predicts the MCS size 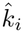 using a dedicated MCS-size prediction head. We evaluate this component using *k*-Prediction Accuracy,

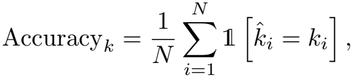

where *k*_*i*_ = |*MCS*_*i*_| is the ground-truth MCS size.

We evaluate conserved-substructure recovery by selecting the highest-ranked reference atoms. Let 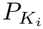 denote the set of the top-*K*_*i*_ ranked atoms for molecular pair *i*, where *K*_*i*_ is the number of atoms selected. We consider two settings: *K*_*i*_ = *k*_*i*_, using the ground-truth MCS size, and 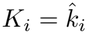, using the predicted MCS size. We quantify overlap with the ground-truth MCS using IoU, precision, and recall:

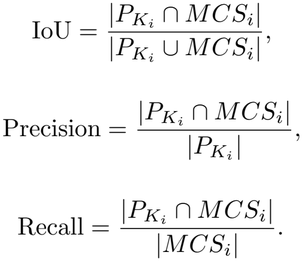

We consider two thresholding strategies that distinguish ranking quality from end-to-end MCS recovery. For ranking-isolated evaluation, we use the ground-truth MCS size, *K*_*i*_ = *k*_*i*_, so that the correct number of atoms is selected. In this setting, the evaluation isolates errors in the atom ranking from errors in MCS-size prediction. Under this setting, precision and recall are equivalent because the number of selected atoms equals the number of atoms in the ground-truth MCS (*K*_*i*_ = *k*_*i*_). Consequently, both metrics have the same numerator and denominator, differing only in interpretation. We therefore report precision alone for this setting. For end-to-end evaluation, we se the model-predicted MCS size, 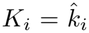. This setting reflects the combined effects of atom-ranking and MCS-size prediction errors and therefore evaluates the complete process of recovering the conserved substructure.

Because atom-level predictions are made independently, the selected atoms may form multiple disconnected components. However, the MCS is defined as a connected molecular substructure. We therefore retain the largest connected component of the selected atoms, the Highlighted Largest Connected Component (HLCC), and evaluate conserved-substructure recovery based on this connectivity-constrained prediction. This procedure ensures that substructure recovery reflects not only overlap with the ground-truth MCS but also the ability to recover a chemically coherent connected structure.

### 4.8 Dataset

We evaluate MolHighlighter using the publicly available MS2DeepScore benchmark dataset [10], which contains 665,174 tandem mass spectra from 44,057 unique molecules. The benchmark partitions molecules into training, validation, and test sets using unique molecular InChIKeys, ensuring that all spectra from a given molecule remain within a single partition and that molecules appearing during evaluation are completely unseen during training. Throughout this work, we restrict the benchmark to positive-ion spectra acquired in the [M+H]^+^ ionization mode.

#### 4.8.1 Conserved-Substructure Dataset

To train and evaluate conserved-substructure prediction, we generate a paired molecular dataset following the MS2DeepScore [10] pair sampling strategy while preserving the official molecule-level train, validation, and test partitions. We first sample 100,000 molecular pairs, where each pair consists of two molecules together with all associated tandem mass spectra.

For each molecular pair, the MCS is computed using RDKit’s MCS function `rdFMCS.FindMCS` with matching atom element type (`atomCompare = rdFMCS.AtomCompare.CompareElements`) and bond order (`bondCompare = rdFMCS.BondCompare.CompareOrderExact`), while requiring ring atoms to match only ring atoms (`ringMatchesRingOnly = True`), prohibiting partial ring matches (`completeRingsOnly = True`), and enforcing atom valence consistency during matching (`matchValences = True`). A timeout of 10 minutes is set. After removing duplicate molecular pairs generated during sampling and discarding MCS computations that exceeded the timeout, the final dataset contains 75,837 unique molecular pairs comprising 69,344 training pairs, 3,195 validation pairs, and 3,298 test pairs. Because the paired dataset inherits the official MS2DeepScore molecule partitions, no molecule appears across the training, validation, and test sets. Additional dataset characteristics, including distributions of spectral similarity, RSS, spectra per molecule, and molecular participation in sampled pairs, are provided in Supplementary Note 1.

#### 4.8.2 FLARE Training Dataset

To train FLARE, we construct a second molecule-level dataset consisting of every unique molecule with at least one available [M+H]^+^ spectrum, irrespective of whether it appears in the paired dataset. The resulting dataset contains 49,147 unique molecules represented by 342,140 tandem mass spectra, and is partitioned into 44,363 training molecules, 2,414 validation molecules, and 2,370 test molecules. These partitions directly follow the official MS2DeepScore benchmark splits, ensuring no molecules appear across splits.

#### 4.8.3 Spectrum Preprocessing

For every spectrum in both datasets, peak molecular subformula annotations were obtained using the exhaustive enumeration algorithm implemented in MIST-CF [26]. These annotations provide the fragment-level molecular formula information required by both MolHighlighter and FLARE.

### 4.9 Evaluation against De Novo Molecular Generation

We evaluated reference-guided conserved-substructure prediction in comparison with de novo molecular generation using the MS2DeepScore benchmark. We restricted evaluation to reference–query spectrum pairs with modified cosine similarity of at least 0.75, 0.85, or 0.95, thereby defining three increasingly stringent regimes of spectral similarity. Each spectrum pair was evaluated in both directions, with one spectrum designated as the query and the other as the reference. The corresponding ground-truth molecular structures were used for evaluation.

For each query spectrum, FRIGID was provided only with the query spectrum, and its rank-1 generated molecule was used as its prediction; the corresponding reference spectrum and molecule were not provided to FRIGID. MolHighlighter was provided with the query spectrum together with the reference spectrum–molecule pair and predicted the conserved substructure between the reference and query molecules. Thus, both methods were evaluated against the same ground-truth query molecule, while differing in whether structural information from a related reference was available.

We evaluated two reference-based baselines. The Reference Molecule baseline uses the complete reference molecule as the predicted structure and represents direct transfer of the reference without conserved-substructure selection. The Oracle MCS consists of the ground-truth MCS and represents the upper bound for a method restricted to recovering reference-supported structure.

To quantify structural recovery, we compared the predicted atom sets with the atoms of the ground-truth query molecule. For FRIGID, the correctly recovered atoms were defined by the MCS between its rank-1 predicted molecule and the ground-truth query molecule. For MolHighlighter and the reference-based baselines, the predicted atom set was compared directly with the query structure. We report intersection over union (IoU), precision, and recall.

Because multiple spectra can represent the same molecular pair, metrics were first aggregated across spectrum pairs corresponding to each unique reference–query molecular pair and then averaged across molecular pairs. This prevents molecular pairs represented by a larger number of spectral measurements from disproportionately influencing the results.

### 4.10 Application of MolHighlighter to an industrialization-gradient metabolomics study

We applied MolHighlighter to the molecular network generated in a previously published untargeted metabolomics study of fecal samples collected across an industrialization gradient [22]. The study included four populations: urban industrial (*n* = 18), rural industrial (*n* = 30), rural traditional (*n* = 41), and isolated traditional (*n* = 16). The original analysis identified ten amino acid-conjugated bile acids with statistically significant abundance differences across the industrialization gradient: phenylalanocholic acid (*P* = 1.9 × 10^*−*6^), leucocholic acid (*P* = 1.69 × 10^*−*7^), leucine-conjugated chenodeoxycholic acid (CHDCA); (*P* = 0.04), tyrosocholic acid (*P* = 7.71 × 10^*−*3^), tyrosine-conjugated deoxycholic acid (*P* = 1.61 × 10^*−*5^), glutamate-conjugated CHDCA (*P* = 1.69 × 10^*−*7^), tryptophan-conjugated CHDCA (*P* = 4.9 × 10^*−*7^), aspartate-conjugated CHDCA (*P* = 1.13 × 10^*−*5^), histidine-conjugated CHDCA (*P* = 6.41 × 10^*−*3^), and histidine-conjugated cholic acid (*P* = 0.04). The leucine-conjugated chenodeoxycholic acid served as a reference node for investigating structurally related, unannotated features.

We examined connections between the annotated reference nodes and unannotated nodes in the molecular network, retaining edges with a modified cosine similarity of at least 0.7. When multiple edges connected an unannotated feature to replicate nodes representing the same reference metabolite, we retained the edge with the highest modified cosine similarity. We used the MH-DreaMS model for this analysis because molecular formula annotations were unavailable for the unannotated features.

To investigate whether these relationships extended to unannotated features associated with leucine-conjugated CHDCA, we selected the highest-spectral-similarity node from each connected cluster and examined its predicted conserved substructure relative to the annotated reference. We then evaluated the abundance patterns of the two unannotated features whose predicted conserved substructures were consistent with amino acid-conjugated bile acids.

Peak areas for individual features across samples were obtained from the original study. To account for differences in total signal across samples, we normalized each sample by dividing the peak area of each feature by the sum of peak areas across features in that sample. We grouped the samples into industrial populations (urban and rural industrial; *n* = 48) and traditional populations (rural and isolated traditional; *n* = 57). Differences in normalized peak areas between these two groups were assessed using the Kruskal–Wallis test. The resulting *P*-values were used to evaluate whether the unannotated features exhibited abundance patterns consistent with those reported for amino acid-conjugated bile acids.

## 5 Data availability

The MS2DeepScore benchmark dataset can be accessed from https://github.com/matchms/ms2deepscore. The scripts to preprocess the data is available on https://github.com/HassounLab/MolHighlighter/. LC-MS data for the biological case study was downloaded from https://massive.ucsd.edu/ through the identifier MSV000084794, and the corresponding molecular network was downloaded from https://gnps.ucsd.edu/ProteoSAFe/status.jsp?task=b76893f1a07e4cb0be3b603c14cea1b2. The preprocessed benchmark and case study data and model checkpoints are also available on Zenodo [27].

## 6 Code availability

The code for training and running the model, as well as the code required to reproduce the results presented in this study, is publicly available at https://github.com/HassounLab/MolHighlighter.

## 8 Author Contributions Statement

F.Z., Y.Z.C., and S.H. conceived the study and designed the model. F.Z. implemented the models. F.Z. and Y.Z.C. conducted the experiments and evaluations and analyzed the results. Y.Z.C. and S.H. drafted and revised the manuscript. S.H. supervised the project. All authors read and approved the final manuscript.

