## Supporting Information for "Rethinking spectral similarity in metabolomics through spectrum-to-reference similarity"

### Supplementary Figures

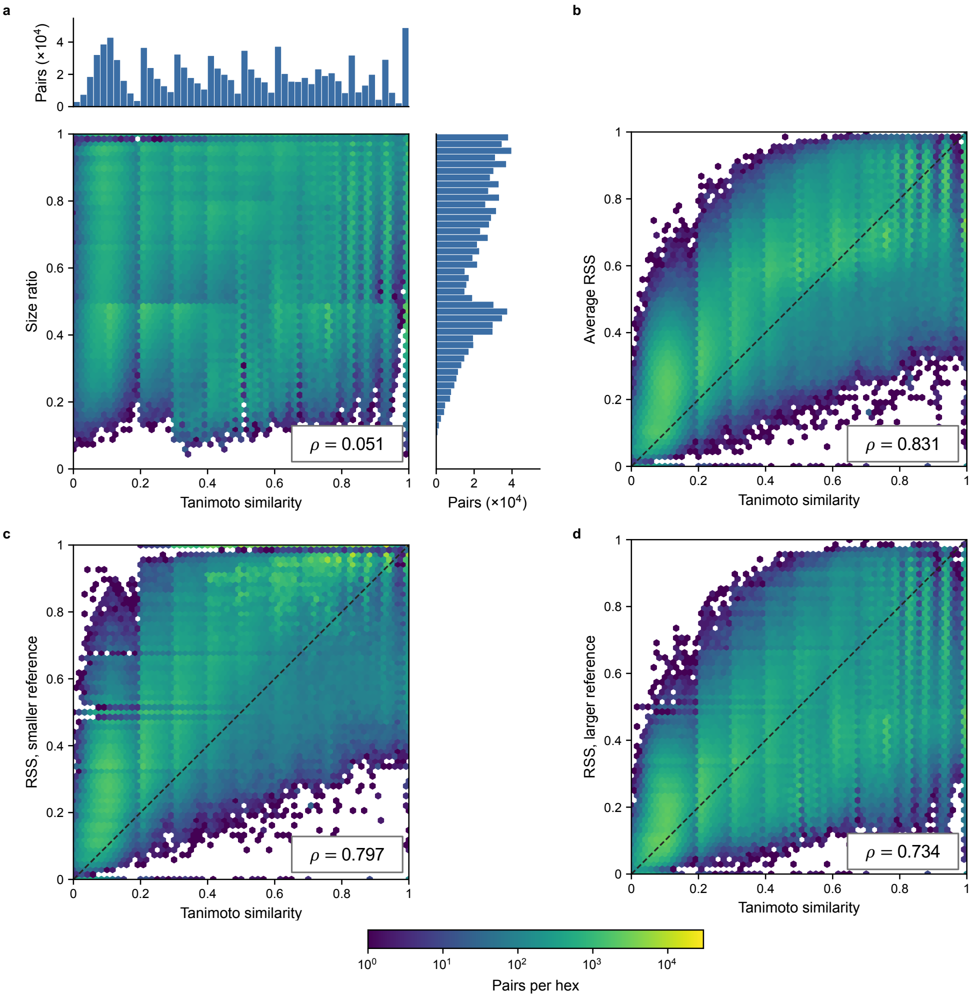

**Fig. Supplementary Fig. 1: Large-scale comparison of Tanimoto similarity and reference structural similarity (RSS). a** Tanimoto similarity and size ratio of $n = 975,865$ sampled molecular pairs for this experiment. The histograms show the marginal pair counts. Tanimoto similarity versus **b** average RSS, **c** RSS with the smaller molecule as the reference, and **d** RSS with the larger molecule as the reference for $947,897$ molecule pairs whose MCS search finished. The dashed line in b-d is y=x.

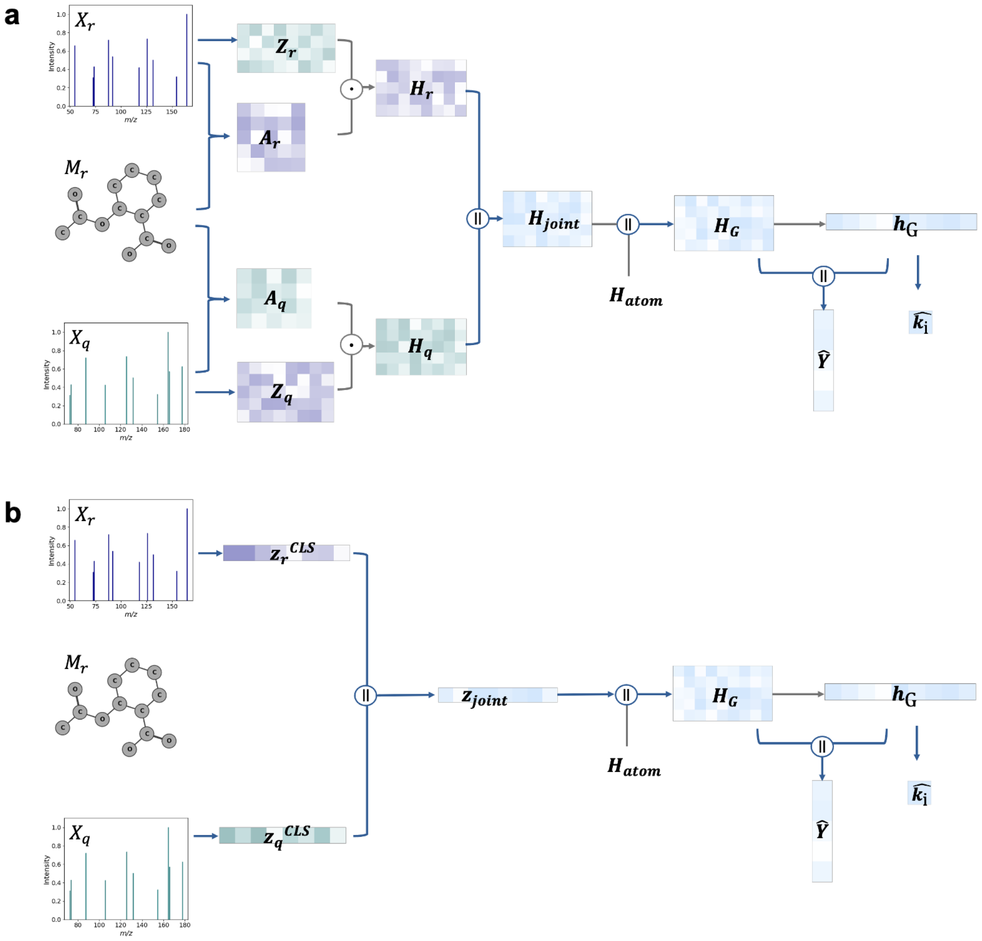

**Fig. Supplementary Fig. 2: Schematic of MolHighlighter and MolHighlighter Variations.** **a** Model architecture for MolHighligher and MolHighlighter-FrozenFLARE. **b** Model architecture for MolHighlighter-FormulaTransformer and MolHighlighter-DreaMS. $\|$ denotes concatenation and $\cdot$ denotes matrix multiplication. Blue arrows and lines represent learnable model parameters while gray lines indicate fixed operations. $\hat{Y}$ represents the predicted atom-level conservation probabilities, while $\hat{k}_i$ denotes the predicted MCS size.

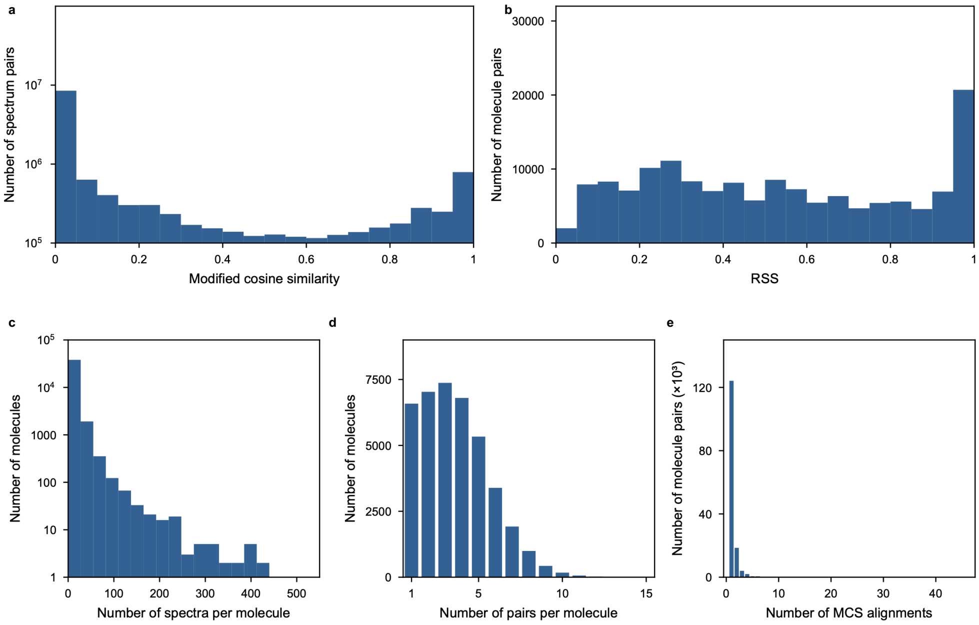

**Fig. Supplementary Fig. 3: Characteristics of the benchmark dataset.** **a** Distribution of modified cosine similarity across spectral pairs. **b** Distribution of Reference Structural Similarity (RSS) across spectral pairs. **c** Distribution of spectra count across unique molecules. **d** Number of sampled molecular pairs containing each molecule. **e** Distribution of number of valid MCS alignments across molecule pairs.

### Supplementary Tables

**Table Supplementary Table 1:** Comparison of structural annotation by MolHighlighter and FRIGID against the ground-truth query molecule across three modified cosine similarity thresholds: (a) $\geq 0.75$, (b) $\geq 0.85$, and (c) $\geq 0.95$.

| Model | IoU | Precision | Recall |
|---|---|---|---|
| **(a) Modified Cosine $\geq$ 0.75**<br>6,305 spectral pairs; 226 unique molecules | | | |
| FRIGID | 0.32 | 0.43 | 0.43 |
| MolHighlighter | 0.33 | 0.73 | 0.35 |
| Reference Mol. | 0.33 | 0.46 | 0.46 |
| Oracle MCS | 0.46 | 1.00 | 0.46 |
| **(b) Modified Cosine $\geq$ 0.85**<br>5,452 spectral pairs; 198 unique molecules | | | |
| FRIGID | 0.32 | 0.43 | 0.43 |
| MolHighlighter | 0.34 | 0.74 | 0.36 |
| Reference Mol. | 0.34 | 0.47 | 0.47 |
| Oracle MCS | 0.47 | 1.00 | 0.47 |
| **(c) Modified Cosine $\geq$ 0.95**<br>3,167 spectral pairs; 134 unique molecules | | | |
| FRIGID | 0.31 | 0.42 | 0.42 |
| MolHighlighter | 0.36 | 0.75 | 0.38 |
| Reference Mol. | 0.35 | 0.49 | 0.49 |
| Oracle MCS | 0.49 | 1.00 | 0.49 |

**Table Supplementary Table 2:** Performance of MolHighlighter and MolHighlighter variations. Each entry is the mean across molecule pairs, with the 95% bootstrap confidence interval in brackets. Bold marks the best mean. Mean absolute error (MAE) quantifies the average absolute difference between the predicted and ground-truth MCS sizes, $|\hat{k}_i - k_i|$, in atoms. The lowest mean is best. $k_i$ accuracy is the fraction of spectrum pairs whose predicted $k_i$ equals $|\text{MCS}|$. IOU is the MCS reconstruction score. Ground-truth $k_i$ selects $|\text{MCS}|$ atoms. Predicted $k_i$ selects the predicted size after clipping it to the reference. Precision is $|\text{top-}k \cap \text{MCS}|/k$ and recall is $|\text{top-}k \cap \text{MCS}|/|\text{MCS}|$. MH-FT: MH-FormulaTransformer, MH-FF: MH-Frozen FLARE

| | Random | MH-DreaMS | MH-FT | MH-FF | MolHighlighter |
|---|---|---|---|---|---|
| Average precision | 0.500<br>[0.493, 0.506] | 0.730<br>[0.722, 0.737] | 0.751<br>[0.743, 0.759] | 0.766<br>[0.759, 0.774] | **0.775**<br>**[0.768, 0.783]** |
| Exact MCS match rate | 0.075<br>[0.068, 0.082] | 0.287<br>[0.277, 0.298] | 0.309<br>[0.297, 0.321] | 0.340<br>[0.328, 0.352] | **0.375**<br>**[0.364, 0.386]** |
| $k_i$ accuracy | 0.046<br>[0.044, 0.048] | 0.209<br>[0.200, 0.217] | 0.253<br>[0.242, 0.264] | **0.271**<br>**[0.260, 0.282]** | 0.260<br>[0.251, 0.270] |
| Mean absolute error | 8.82<br>[8.69, 8.95] | 3.52<br>[3.43, 3.62] | 3.08<br>[2.98, 3.18] | 2.78<br>[2.68, 2.87] | **2.59**<br>**[2.51, 2.67]** |
| IOU, ground-truth $k_i$ | 0.197<br>[0.191, 0.202] | 0.543<br>[0.534, 0.553] | 0.572<br>[0.562, 0.583] | 0.592<br>[0.582, 0.602] | **0.611**<br>**[0.601, 0.620]** |
| Precision, ground-truth $k_i$ | 0.430<br>[0.423, 0.438] | 0.648<br>[0.640, 0.657] | 0.671<br>[0.661, 0.680] | 0.688<br>[0.679, 0.697] | **0.698**<br>**[0.690, 0.707]** |
| IOU, predicted $k_i$ | 0.196<br>[0.193, 0.200] | 0.463<br>[0.455, 0.471] | 0.497<br>[0.488, 0.506] | 0.525<br>[0.516, 0.534] | **0.543**<br>**[0.535, 0.552]** |
| Precision, predicted $k_i$ | 0.431<br>[0.424, 0.439] | 0.647<br>[0.638, 0.655] | 0.666<br>[0.656, 0.675] | 0.676<br>[0.667, 0.685] | **0.684**<br>**[0.676, 0.693]** |
| Recall, predicted $k_i$ | 0.522<br>[0.519, 0.526] | 0.591<br>[0.583, 0.599] | 0.625<br>[0.615, 0.634] | 0.656<br>[0.647, 0.664] | **0.663**<br>**[0.655, 0.672]** |

**Table Supplementary Table 3: Model hyperparameters.** MH-D: MH-DreaMS, MH-FT: MH-FormulaTransformer

| | |
|---|---|
| MH-D | dropout: 0.06997938834207798<br>learning rate: 0.00017917660636679813<br>proj dim: 256<br>GCN layers: [128, 128, 128, 128, 128]<br>mlp layers: [512, 512, 512]<br>mlp k layers: [128] |
| MH-FT | dropout: 0.06997938834207798<br>learning rate: 0.00017917660636679813<br>spec enc dim: [1024, 1024, 1024]<br>dmodel: 256<br>nheads: 4<br>num transformer layers: 3<br>ff dim: 2048<br>proj dim: 256<br>GCN layers: [128, 128, 128, 128, 128]<br>mlp layers: [512, 512, 512]<br>mlp k layers: [128] |
| MolHighlighter | dropout: 0.06997938834207798<br>flare dropout: 1.971641309668234e-05<br>learning rate: 0.00017917660636679813<br>spec enc dim: [1024, 1024, 1024]<br>dmodel: 256<br>nheads: 4<br>num transformer layers: 3<br>ff dim: 2048<br>proj dim: 256<br>GCN layers: [128, 128, 128, 128, 128]<br>mlp layers: [512, 512, 512]<br>mlp k layers: [128] |

### Supplementary Notes

#### Supplementary Note 1: Benchmark Data Statistics

The paired dataset spans a broad range of molecular similarities, making it well suited for evaluating conserved-substructure prediction. Modified cosine similarities between paired spectra (Figure Supplementary Fig. 3a) range from weakly to highly related analogues, while the distribution of Reference Structural Similarity (RSS) (Figure Supplementary Fig. 3b) demonstrates substantial diversity in the fraction of conserved molecular structure shared between molecule pairs.

The retained multiple-spectrum design of the MS2DeepScore benchmark provides an average of 7.47 tandem mass spectra per molecule (Figure Supplementary Fig. 3c), capturing variation arising from different acquisition conditions while representing the same underlying molecular structure. At the same time, each molecule participates in only a small number of sampled molecular pairs (Figure Supplementary Fig. 3d), preventing individual compounds from disproportionately influencing model training.

Most molecular pairs (84%) possess a unique MCS alignment on the reference molecule, whereas the remaining 16% admit multiple equally valid alignments (Figure Supplementary Fig. 3e). These ambiguous cases introduce unavoidable label uncertainty because MolHighlighter predicts atom membership independently rather than modeling a joint distribution over equivalent alignments. Instead of excluding these examples or introducing a more complex generative formulation, we retain all pairs and optimize the expected binary cross-entropy over all valid alignments. This choice reflects the ambiguity encountered during inference, where the existence of multiple valid alignments is unknown.
